# Seize it from below: a new kinematic approach to the “elongate chelicera problem” in *Acutiramus* (Pterygotidae, Eurypterida)

**DOI:** 10.64898/2026.12.23.776380

**Authors:** Michel Schmidt, Roland R. Melzer, Simon J. Braddy

**Author notes:** Corresponding author: Michel Schmidt.

## Abstract

Pterygotids (Eurypterida, Chelicerata) were active nektonic predators and among the largest eurypterids. For decades, their long chelicerae, featuring a trochanter longer than the chela, raised questions about how food actually reached the mouth, which we recently termed the “elongate chelicera problem.” In contrast to our previous study, we here explored a bottom-up rather than a top-down movement approach using a modified 3D model of *Acutiramus cummingsi* with a horizontal, transverse epistomal joint, analyzing both single (sROM) and total (tROM) range of motion. The chelicera functioned like a pendulum moving beneath the animal, with excursion angles of 173.0° (body-trochanter), 179.2° (trochanter-fixed ramus), and 89.5° (fixed ramus-free ramus). With the chela flexed anteriorly and the trochanter pointing posteriorly, chela tips reached within 6 cm of the epistome. Such predators grabbed prey up to ∼15 cm in diameter using strikes extending ∼54 cm anterior and ventral to the epistome. Forward kinematics revealed that the classical tROM covered only 5% of the swept volume (∼20 vs. 405 liters). Quasi-steady estimates indicate that drag and added mass dominated the movement. Plausible strikes lasted ∼0.5–1 s with chela-tip velocities of 1.7–3.5 m/s; stomatopod-like strikes were impossible. Pterygotids are thus interpreted as rather slow-swimming ambush predators, hovering at least ∼54 cm above the substrate with chelicerae folded beneath them to strike from below. Their elongate chelicerae worked as an efficient prey-capture and prey-transport apparatus, functionally convergent with the raptorial appendages of mantis shrimps, which supports their status as specialized predators.

## Introduction

The Paleozoic era marked the emergence of eurypterids, aquatic chelicerate arthropods distinguished by their varied limb structures. These creatures thrived in habitats spanning marine to brackish and freshwater environments (Braddy, 2001) and existed from the Early Ordovician (Van Roy et al., 2025) through the Late Permian (Poschmann and Rozefelds, 2022). The largest eurypterids belonged to the family Pterygotidae Clarke and Ruedemann, 1912, with some species attaining lengths of about 2.5 meters (Braddy et al., 2008; Briggs and Roach, 2020; Braddy, 2023). During the Silurian and Devonian (specifically from the Llandovery to the Middle Devonian) they were dominant aquatic predators (Lamsdell, 2017, 2025).

A key feature of these animals was their elongated chelicerae, which included an extended trochanter (element 1) and a chela (claw). The chela consisted of a fixed ramus (element 2) and a free ramus (element 3), both bearing differently sized denticles that are diagnostic at species level (Braddy, 2023, fig. 1; Lamsdell, 2025; Wang et al., 2025). Notably, the fixed ramus of *Acutiramus* Ruedemann, 1935, featured a large, obliquely oriented denticle.

**Figure 1.**
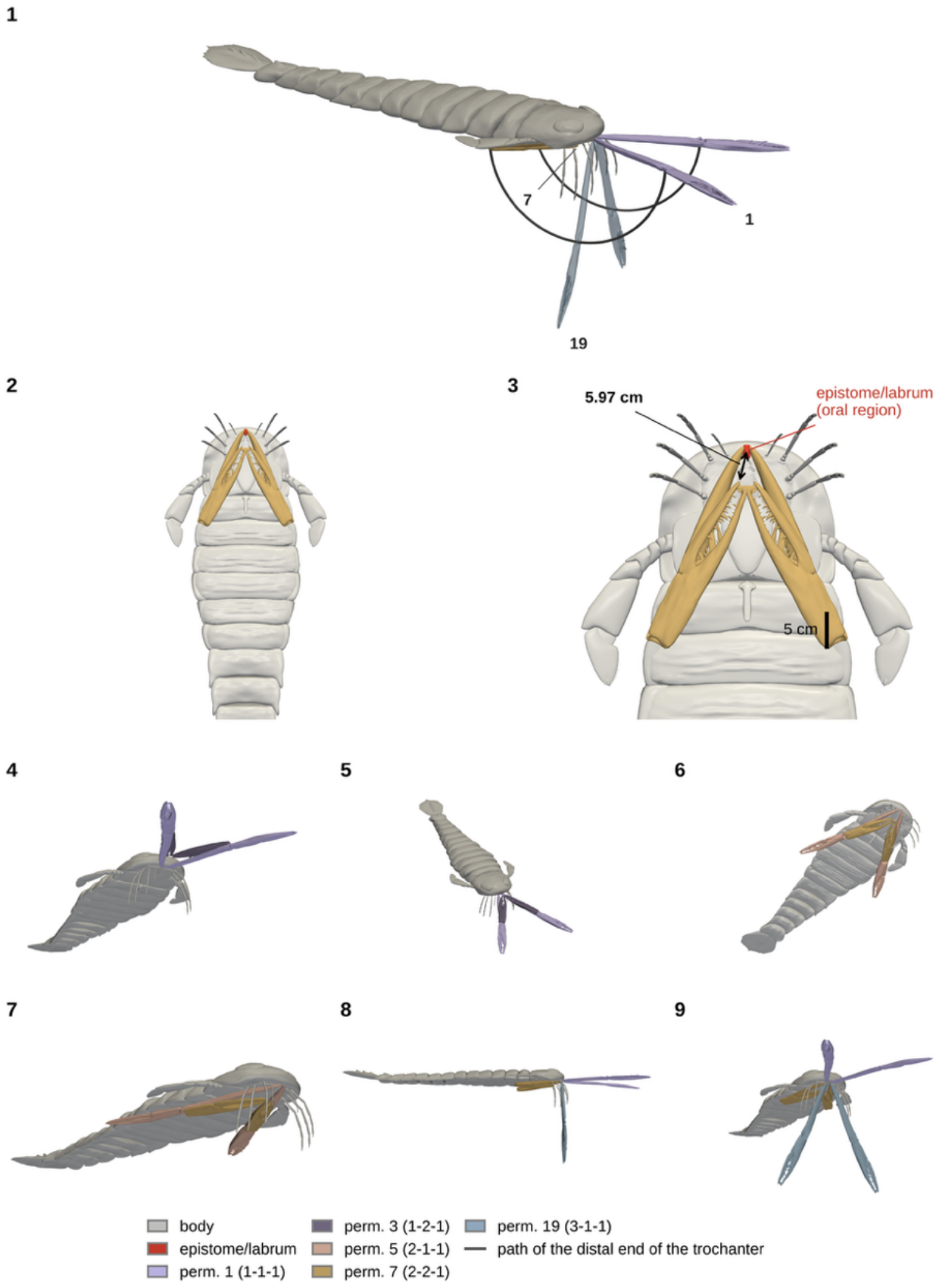
The new kinematic mode of the chelicerae of *Acutiramus* on the hand-built 3D model (body gray). **(1)** Dorsolateral oblique view of the strike from below, both chelicerae swing like a pendulum from the transport position folded beneath the body (permutation 7) through the vertical (permutation 19) to the anterior strike position (permutation 1); black lines, circular paths of the distal end of the trochanter (joint 2) during the swing of joint 1; numbers mark the tips of the free rami; **(2)** ventral view of the transport position (permutation 7), trochanters folded beneath the body, chelae folded forward, with their tips at the epistome/labrum complex (oral region, red); **(3)** close-up of (2), the tip of the free ramus lies 5.97 cm from the center of the epistome (closest point of the chela 4.7 cm from its surface); **(4–9)** selected permutations of both chelicerae: **(4, 5)** permutations 1 and 3, anteroventral and anterodorsal oblique views (whole animal in 5); **(6, 7)** permutations 5 and 7, ventral and anterolateral oblique views; **(8, 9)** sequence 7-19-1, lateral (whole animal in 8) and anterolateral oblique views. Numbers in parentheses: positions of el1-el2-el3 (el1, trochanter; el2, fixed ramus; el3, free ramus; 1, 2 = maximum positions; 3 = mid-position). Postures of permutations with mid-positions were computed by forward kinematics. Left chelicera mirrored from the right. Scale bar in (3) is 5 cm; the chelicera is scaled to ∼60 cm.

Pterygotids are widely regarded as active predators that depended on vision and occupied high trophic levels (Woodward, 1872; Romer, 1933; Selden, 1984; Bicknell et al., 2022; Braddy, 2023). However, some research has cast doubt on whether *Acutiramus* shared comparable predatory traits (Plotnick and Baumiller, 1988; Laub et al., 2010; Anderson et al., 2014; McCoy et al., 2015). To secure prey rapidly, pterygotids employed chelicerae that provided a substantial mechanical advantage (Selden, 1984). These appendages bear a striking resemblance to the harpoon-like claws of stomatopods (Selden, 1984) and also show parallels to the raptorial chelicerae of solifuges (van der Meijden et al., 2012). In the extinct putative stem-group chelicerates (Megacheira), the short great appendages possess an elbow joint between the peduncle and the claw, as seen, for instance, in *Yohoia tenuis* Walcott, 1912, which may have used a snapping motion akin to that of a stomatopod (Haug et al., 2012).

Once captured, prey was likely maneuvered toward the mouth, situated on the ventral midline between the coxae of appendages II–VI. There, the metastoma and coxal gnathobases crushed the food (Kjellesvig-Waering, 1964; Chlupáč, 1994; Bicknell et al., 2022; Braddy, 2023). The precise mechanism by which prey was transported using such elongated chelicerae (lacking such an elbow joint and thus comprising only three elements) has remained unresolved.

We previously developed a virtual model of *Acutiramus cummingsi* (Schmidt and Melzer, 2024) to conduct the first 3D kinematic and range-of-motion analyses in this species. We introduced the terms euthygnathous (for chelicerae aligned parallel to the body’s longitudinal axis) and klinognathous (for those angled against it) and evaluated four kinematic settings for mediolateral and dorsoventral movements. The disparity in length between the chela and trochanter creates what we termed the “elongate chelicera problem” (Schmidt and Melzer, 2024): none of these settings brought the chela tip close enough to the mouth for direct prey transfer.

Beyond these standard “top-down” configurations, we also portrayed a “bottom-up” movement pattern as a hypothetical alternative (Schmidt and Melzer, 2024, fig. 8), though we did not quantify it. In this motion, the chela flexes forward while the trochanter retracts backward and downward, potentially enabling the chelicerae to function like a stomatopod’s raptorial limb. However, we considered this mode improbable because, with the model’s joint angles of 120° at joint 1 and 145° at joint 2, prey could not reach the mouth region.

Here, we apply quantitative methods to reassess the bottom-up movement mode. First, we refine the 3D model of *Acutiramus cummingsi*. Next, we examine whether the chela can deliver prey directly to the mouth region when both proximal joints operate within ranges of ∼173–179°. Then, we calculate the total range of motion (tROM) and single range of motion (sROM) and adjust these values using intermediate positions derived from forward kinematics. Subsequently, we compare these joint angles to those observed in extant harvestmen with elongated chelicerae, such as *Ischyropsalis* C.L. Koch, 1839 (Schmidt et al., 2024). Following this, we derive the quasi-steady hydrodynamic and metric implications. Finally, we evaluate how these findings influence body posture, swimming, and prey capture in pterygotids and discuss why a “bottom-up” movement is more likely to have been realized than a “top-down” configuration.

## Materials and methods

### Three-dimensional model and kinematic configuration

Our previous 3D model of *Acutiramus cummingsi* (Grote and Pitt, 1875) (Schmidt and Melzer, 2024), which integrates morphological data from Clarke and Ruedemann (1912), Størmer (1955), and Bicknell et al. (2023a), was revised in Blender 5.1. We refer the model to *A. cummingsi*, the senior synonym of *Pterygotus buffaloensis*, which is the nominal type species of *Acutiramus* (Kjellesvig-Waering, 1964; Lamsdell, 2025); the chelicerae of the model are based on the specimens that Clarke and Ruedemann (1912) described as *P. buffaloensis* and on the chelicerae figured as *A. cummingsi* by Bicknell et al. (2023a, fig. 3). The modifications included a thicker and more voluminous body, as well as a new attachment of the chelicerae to the epistome/labrum complex, including a redesigned trochanter. The exact thickness of the individual cheliceral components and the width of the spaces occupied by arthrodial membranes are unknown. The corresponding assumptions in our previous study (Schmidt and Melzer, 2024) are considered conservative and are extended in the present study, and the joints concerned were redesigned to permit the excursion angles analyzed here. As in our previous study, the chelicera was scaled to a length of about 60 cm; measured on the model in the fully extended position, it spans 59.9 cm from the center of the epistome to the tip of the fixed ramus, and the free ramus was modeled on the outer side of the chela. Morphological terminology follows Clarke and Ruedemann (1912), Tollerton (1989), Schmidt and Melzer (2024), and Lamsdell (2025), with element 1 (el1), trochanter; element 2 (el2), fixed ramus; element 3 (el3), free ramus; joint 1, joint between the body and the trochanter; joint 2, joint between the trochanter and the fixed ramus; joint 3, joint between the fixed ramus and the free ramus (Schmidt and Melzer, 2024, figs. 1, 3).

The model was imported into Autodesk Maya 2027 and configured as a kinematic marionette following our previous study, with the hypothetical joint axes constructed as cylinders and connected to artificial joints (scientific rotoscoping joints, srjoints; Gatesy et al., 2010) using the XROMM tools (Brainerd et al., 2010). All joints were modeled as bicondylar hinge joints with one degree of freedom. The chelicera was oriented according to the euthygnathous condition (cheliceral orientation angle, COA = 0°), as in setting 1 of our previous study (Schmidt and Melzer, 2024). Unlike in that setting, however, joint axis 1 was positioned horizontally and transverse to the longitudinal body axis (parallel to the Y-axis), allowing the entire chelicera to swing in a vertical plane through the ventral side of the body, like a pendulum, from a forward-facing to a backward-facing position beneath the body. In this configuration, no lateral movement of the entire chelicera was possible. Joint 2 allowed the chela to fold toward the trochanter, whereas joint 3 enabled the chela to open and close. The endpoint of movement was determined by collisions between the polygon meshes.

### Positions, permutations, and range of motion

Each joint was moved between two extreme positions, namely position 1 (trochanter directed forward, chela extended and closed) and position 2 (trochanter folded ventrally beneath the body, chela maximally flexed toward the trochanter and maximally open). This results in 2^3^ = 8 permutations per chelicera (Schmidt and Melzer, 2024, fig. 3D). The angular amplitude of movement (sROM, single range of motion) corresponds to the maximum excursion angle of a joint. To determine the translational amplitude of movement (tROM, total range of motion), the translational coordinates of the center of a reference sphere attached to the tip of the free ramus were recorded for each permutation (origin at the center of the epistome; X, anterior; Y, lateral; Z, dorsal; units in cm). Data for the left chelicera were obtained by inverting the Y-values of the right chelicera.

**Figure 2.**
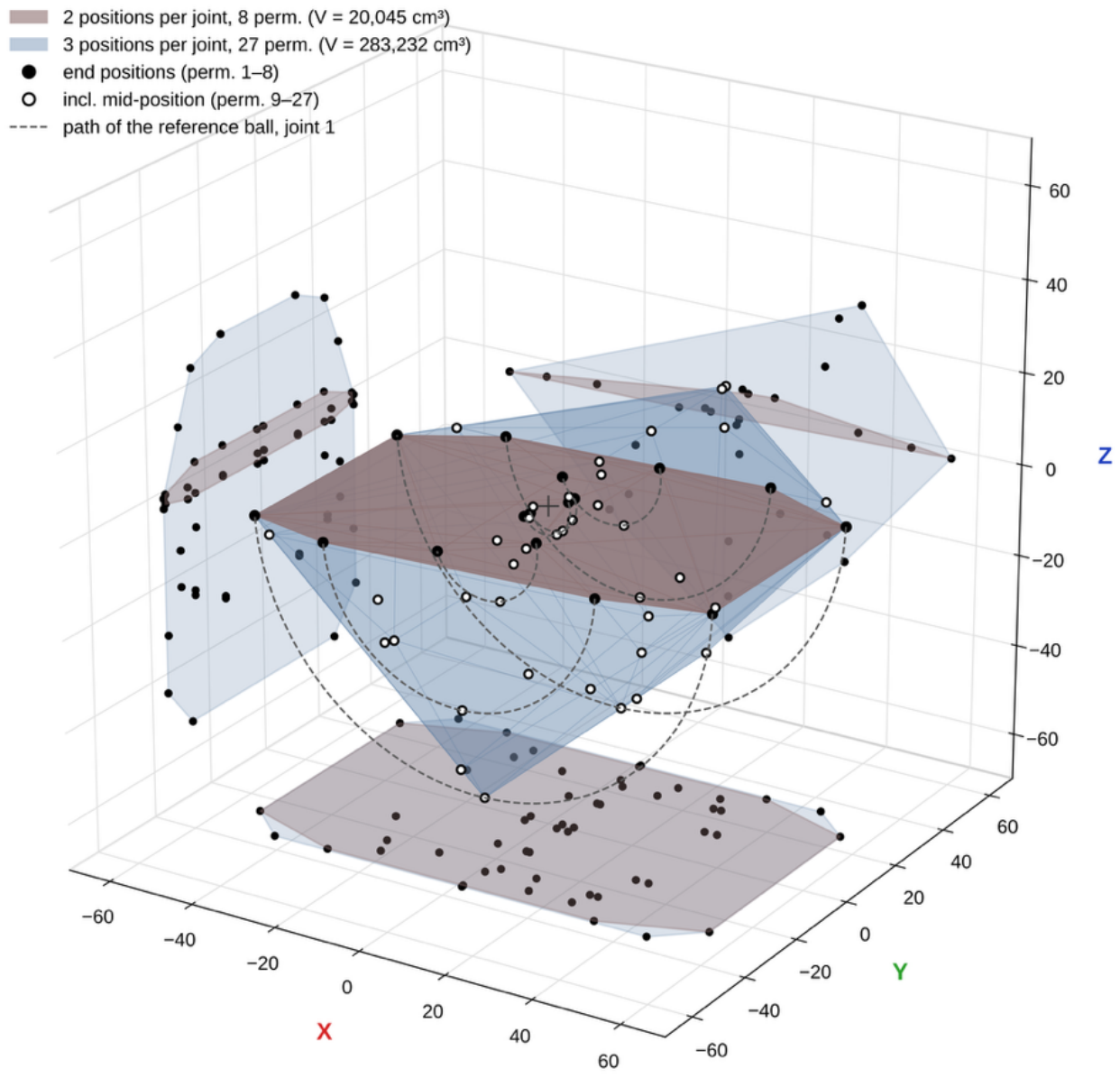
Total range of motion (tROM) of the chelicerae of *Acutiramus* with three positions per joint (27 permutations per chelicera, 54 data points). 3D convex hulls (center) and 2D convex hulls projected onto the XY (dorsal), XZ (lateral), and YZ (anterior) planes. Brown, end positions only (permutations 1–8; V = 20,045 cm^3^); blue, including mid-positions (permutations 1–27; V = 283,232 cm^3^). Filled circles, end positions; open circles, permutations with at least one mid-position; dashed lines, paths of the reference sphere during the swing of joint 1. X, anterior; Y, lateral; Z, dorsal; origin at the center of the epistome; units in cm.

**Figure 3.**
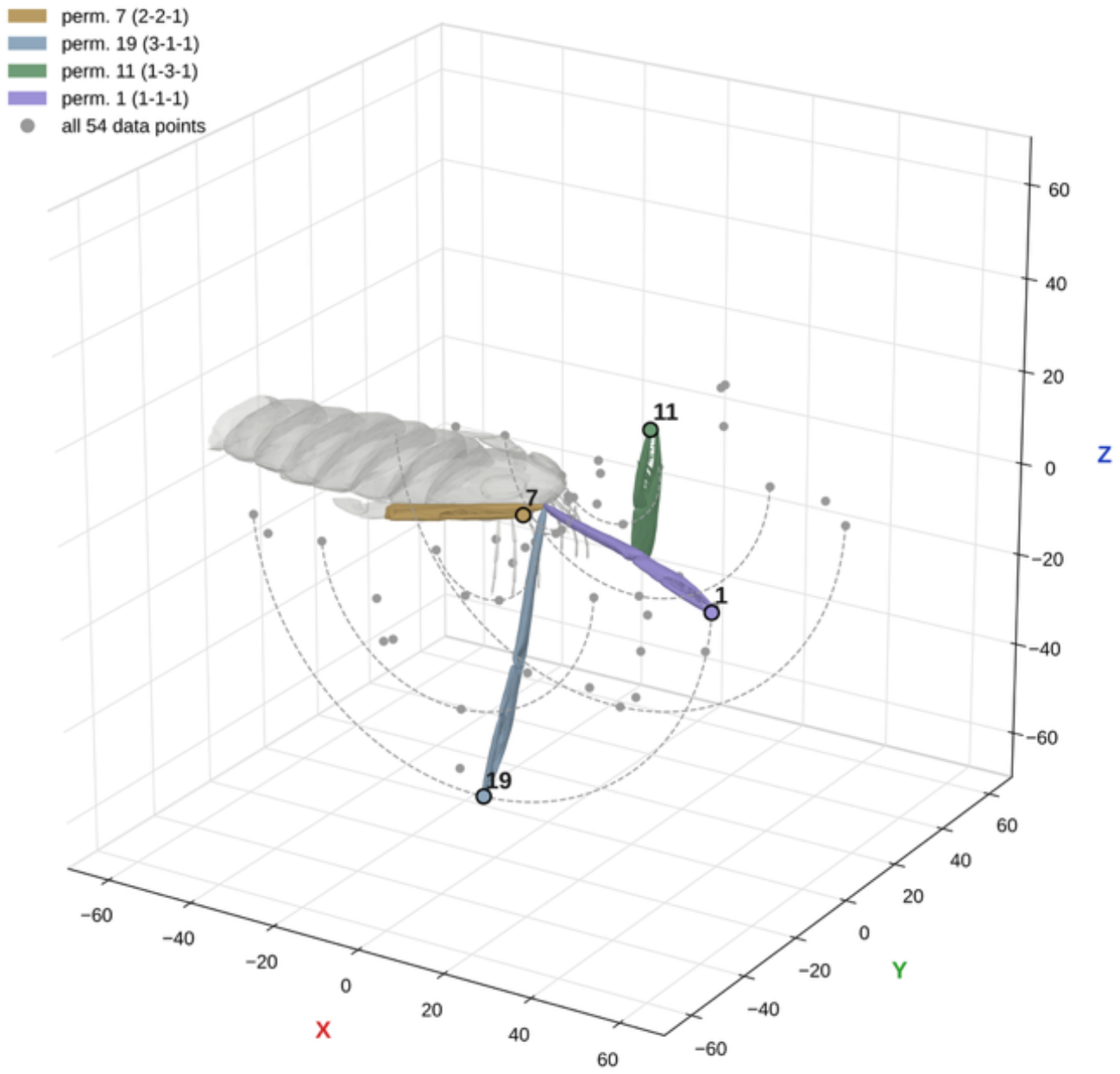
The data points of Fig. 2 (gray) related to the right chelicera in four permutations, shown with the anterior part of the body: 7 (2-2-1; folded beneath the body, tip at the oral region), 19 (3-1-1; hanging vertically), 1 (1-1-1; directed anteriorly), and 11 (1-3-1; chela at mid-flexion raised above the trochanter, accounting for the positive Z values). Numbers in parentheses: positions of el1-el2-el3 (el1, trochanter; el2, fixed ramus; el3, free ramus; 1, 2 = maximum positions; 3 = mid-position). Axes as in Fig. 2.

### Intermediate positions (forward kinematics)

Since classical tROM only records the endpoint positions of each joint, the intermediate positions along the joints’ circular trajectories were calculated using forward kinematics. In summary, the joint axes (orientation, position, and angle) were derived from the rigid-body motion of each cheliceral component between its endpoint positions in the Maya exports, and the reference sphere was rotated around these axes for each fraction of the respective joint angle; the eight positions measured in Maya were reproduced exactly (deviation < 0.001 cm). The procedure was implemented in a custom Python script, which also performed all further analyses and generated the figures. The joint angles derived in this manner (173.0°, 179.2°, and 89.5° for joints 1–3) are more accurate than the values read from Maya and are reported as sROM values.

A third position, corresponding to the exact midpoint between positions 1 and 2, was added for each joint (3^3^ = 27 permutations per chelicera; permutations 1–8 correspond to those in Schmidt and Melzer, 2024; Supplementary Data 1), and the convergence of the envelope volume was tested with up to 33 positions per joint (33^3^ = 35,937 permutations). Poses on a grid of nine positions per joint (9^3^ = 729 poses) were checked for collisions of the fixed or free ramus with the body, including the prosomal appendages (VTK collision filter in PyVista; Sullivan and Kaszynski, 2019). The Python code was improved by suggestions of Claude Code (Anthropic) based on a custom-made script for implementing the forward kinematics and the collision analyses. The authors take full responsibility for the code and all results.

### Visualization, volumes, and metric parameters

Scatter plots, convex hulls, and their volumes were calculated in Python 3 using NumPy (Harris et al., 2020), SciPy (scipy.spatial.ConvexHull, Qhull; Barber et al., 1996; Virtanen et al., 2020), and Matplotlib (Hunter, 2007), following the method described in Schmidt et al. (2024). The two-dimensional hulls for the XY (dorsal), YZ (anterior), and XZ (lateral) projections are displayed in their corresponding planes in the three-dimensional plots. For comparison with *Ischyropsalis* (SCL configuration; Schmidt et al., 2024), the coordinates were divided by cheliceral length L (*Acutiramus*: 59.9 cm; *Ischyropsalis*: 0.5 cm; in both measured from the origin to the tip of the fixed ramus), and the volumes were divided by L^3^.

The metric parameters (Table 1) were measured on the 3D model, and chela opening was defined as the distance between the tip of the free ramus in the open position and the nearest point on the fixed ramus; distances to the mouth region were also measured, both to the center of and to the surface of the epistome/labrum complex. The rendered visualizations were generated using PyVista (Sullivan and Kaszynski, 2019).

**Table 1.**
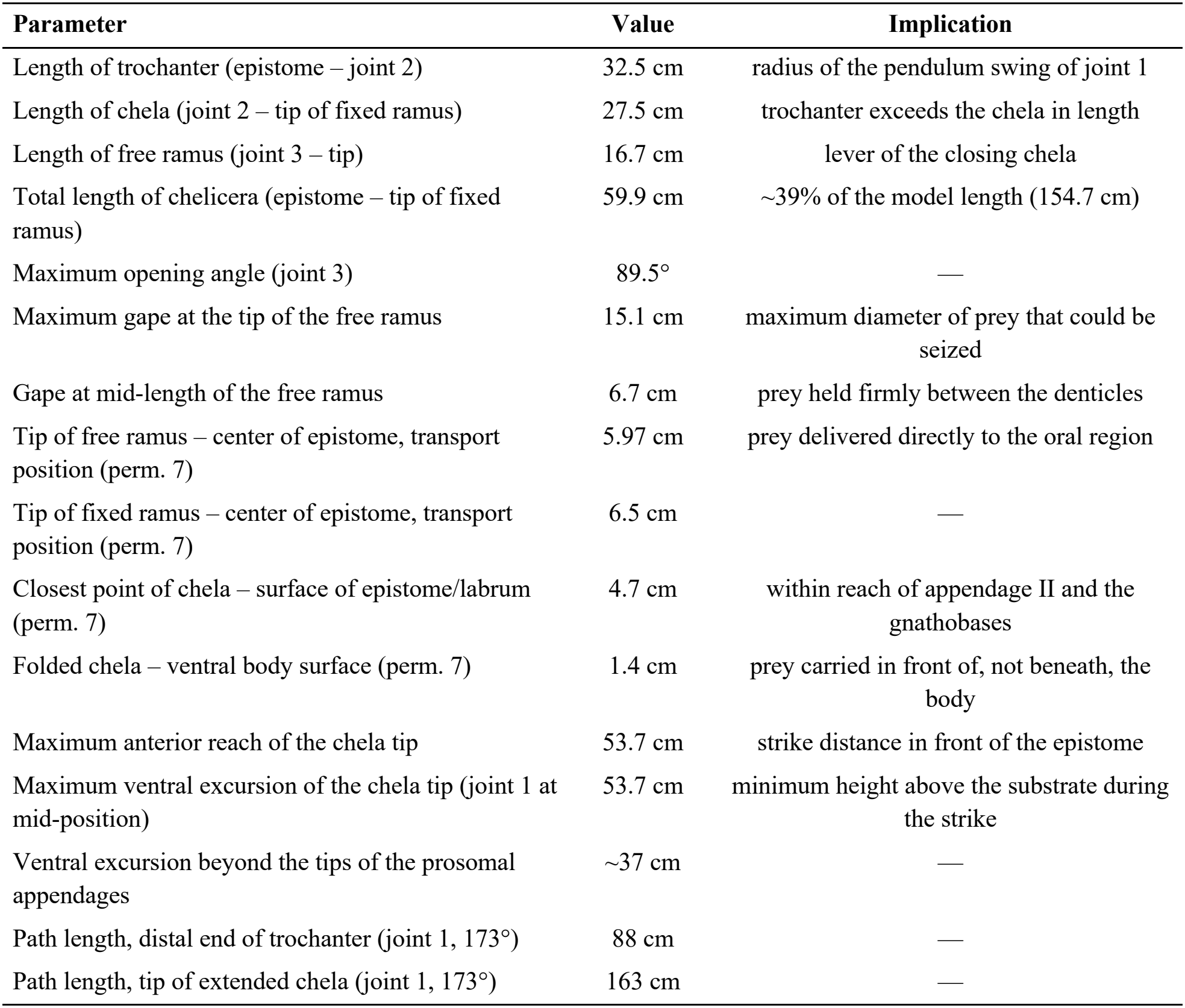
Metric parameters of the chelicera of *Acutiramus* (model scaled to a chelicera length of ∼60 cm) and their functional implications in the new kinematic mode. Measured on the 3D model and the forward-kinematic chain.

### Quasi-steady hydrodynamic estimates

The hydrodynamic consequences of the postures and of the strike were estimated with a quasi-steady approach, without computational fluid dynamics. (1) As a proxy for pressure drag during slow forward swimming (Knight, 1997), the frontal area of the animal, i.e., its area projected onto the YZ plane in anterior view, was calculated for the body alone and with both chelicerae in permutations 7, 5, 1 and 19. (2) The swing of joint 1 was modeled with strip theory (Vogel, 1994), in which a strip of the chelicera at distance r from joint axis 1 moves with speed ωr and experiences a drag force ½ρC_D_(ωr)^2^dA, where dA is its area projected perpendicular to the direction of motion; integration yields a drag torque Kω^2^ with K = ½ρC_D_∫r^3^dA.

Together with the moment of inertia of the chelicera (I_s_; mesh volume and an assumed density of 1100 kg m^−3^) and the added-mass moment of inertia of the surrounding water (I_a_; cylindrical strips, added-mass coefficient 1.0; Vogel, 1994), the equation of motion for a constant muscle torque M is (I_s_ + I_a_) d^2^θ/dt^2^ = M − K(dθ/dt)^2^. Because M is unknown, the duration of the swing over the full joint angle (173.0°) was calculated as a function of M, and the torque required for prescribed durations. Sea water density was set to 1025 kg m^−3^ and C_D_ to 1.1 (range 0.8–1.4), as for cylinders at Reynolds numbers of 10^3^–10^5^ (Hoerner, 1965); gravity and buoyancy were neglected. Results are listed in Table 2.

**Table 2.** Quasi-steady hydrodynamic estimates for the rotation of the chelicera about joint axis 1 (173°) in sea water (ρ = 1025 kg m^−3^), with a drag coefficient of 1.1 (range 0.8–1.4) and an added-mass coefficient of 1.0. I_s_, moment of inertia of the chelicera (density 1100 kg m^−3^); I_a_, added-mass moment of inertia; K, drag-torque coefficient. Values for the strike with the chela closed; required torques for prescribed strike durations.

| **Parameter / strike duration** | **Value / required torque M** | **Tip speed at the end of the strike** |
|---|---|---|
| Volume / mass of the chelicera | 293 cm<sup>3</sup> / 0.32 kg | — |
| Moment of inertia I<sub>s</sub> / added mass I<sub>a</sub> (strike, chela closed) | 0.032 / 0.112 kg m<sup>2</sup> | — |
| Drag-torque coefficient K (strike, chela closed / open) | 0.59 / 0.56 N m s<sup>2</sup> | — |
| I<sub>s</sub> / I<sub>a</sub> / K (transport, chela folded) | 0.013 / 0.025 kg m<sup>2</sup> / 0.065 N m s<sup>2</sup> | — |
| Strike duration 25 ms (cf. *Lysiosquillina*) | 7,200–11,900 N m | 70 m/s |
| Strike duration 0.1 s | 450–740 N m | 17 m/s |
| Strike duration 0.2 s | 110–190 N m | 8.7 m/s |
| Strike duration 0.5 s | 18–30 N m | 3.5 m/s |
| Strike duration 1.0 s | 4.5–7.4 N m | 1.7 m/s |

## Results

### Single range of motion (sROM)

The maximum excursion angles were 173.0° in joint 1, 179.2° in joint 2 and 89.5° in joint 3 (Table 3). Compared with setting 1 of our previous study (Schmidt and Melzer, 2024), the sROM thus increased by 53.0° in joint 1, 34.2° in joint 2 and 19.5° in joint 3. The excursion angles of joints 1 and 2 also exceed those of the extant harvestmen *Ischyropsalis muellneri* Hamann, 1898 (121.1° and 158.6°) and *I. hellwigii* (Panzer, 1794) (101.1° and 133.9°), whereas the opening angle of the chela (joint 3) remains below that of both *Ischyropsalis* species (113.5° and 103.6°; Schmidt et al., 2024).

**Table 3.** Single range of motion (sROM; maximum excursion angles in °) of the chelicera of *Acutiramus* in the new kinematic mode, compared with setting 1 of Schmidt and Melzer (2024) and with *Ischyropsalis muellneri* and *I. hellwigii* (Schmidt et al., 2024).

| **Joint** | **Enabled motion** | ***Acutiramus*, this study** | ***Acutiramus*, Schmidt and Melzer (2024), setting 1** | ***I. muellneri* (data from Schmidt et al., 2024)** | ***I. hellwigii* (data from Schmidt et al., 2024)** |
|---|---|---|---|---|---|
| Joint 1 (body-el1) | swing of the entire chelicera (dorsoventral) | 173.0 | 120 | 121.1 | 101.1 |
| Joint 2 (el1-el2) | flexion of the chela against the trochanter | 179.2 | 145 | 158.6 | 133.9 |
| Joint 3 (el2-el3) | opening and closing of the chela | 89.5 | 70 | 113.5 | 103.6 |

### Total range of motion (tROM)

In permutations 1 to 4, the trochanter was directed forward; in permutations 5 to 8, it was folded beneath the prosoma and the anterior part of the opisthosoma (Fig. 1). The reference sphere reached 53.7 cm in the anterior direction (permutation 1) and, with the chela open, up to 34.0 cm in the lateral direction (permutation 2). When the chela was folded toward the trochanter, its tip was only 5.97 cm from the epistome; in permutation 7, it was positioned 5.0 cm posterior to, 1.1 cm lateral to, and 3.0 cm below it, i.e., close to the oral region (Fig. 1.2, 1.3; Supplementary Data 1). In this position, the tips of the right and left fixed rami were located on the midline, anterior to the oral region; their slight overlap (≤ 0.5 cm) resulted from the mesh geometry at the tapered tips and was not considered a collision.

Because the anterior and folded final positions of joint 1 were located at virtually the same height, the 16 final positions were confined to a horizontal layer extending from 4.6 cm below to 2.7 cm above the epistome (convex hull volume: 20,045 cm^3^; Supplementary Data 2). Normalized relative to cheliceral length (V/L^3^ = 0.093), this volume was smaller than that observed in *I. muellneri* (0.273) and *I. hellwigii* (0.380; Supplementary Data 3).

When intermediate positions were included, the tROM extended far beyond this layer (Figs. 2, 3). When joint 1 was in an intermediate position, the chelicera hung vertically, with the reference sphere located 53.7 cm below the epistome (permutation 19); when the chela was half-flexed, it reached up to 27.2 cm above the forward-directed trochanter (permutations 11 to 13), the only positions clearly located dorsal to the epistome. The convex hull encompassing the 27 permutations comprised 283,232 cm^3^. As the number of positions per joint increased, the volume converged toward ∼405 liters (404,966 cm^3^ at 33 positions per joint; Fig. 4), of which the eight classical permutations represented only 4.9% and the 27 permutations 70%. Only 16 of the 729 investigated poses (2.2%), all intermediate, exhibited contact between the fixed or free ramus and the body or prosomal appendages; these poses were located within the convex hull and did not affect the volumes.

**Figure 4.**
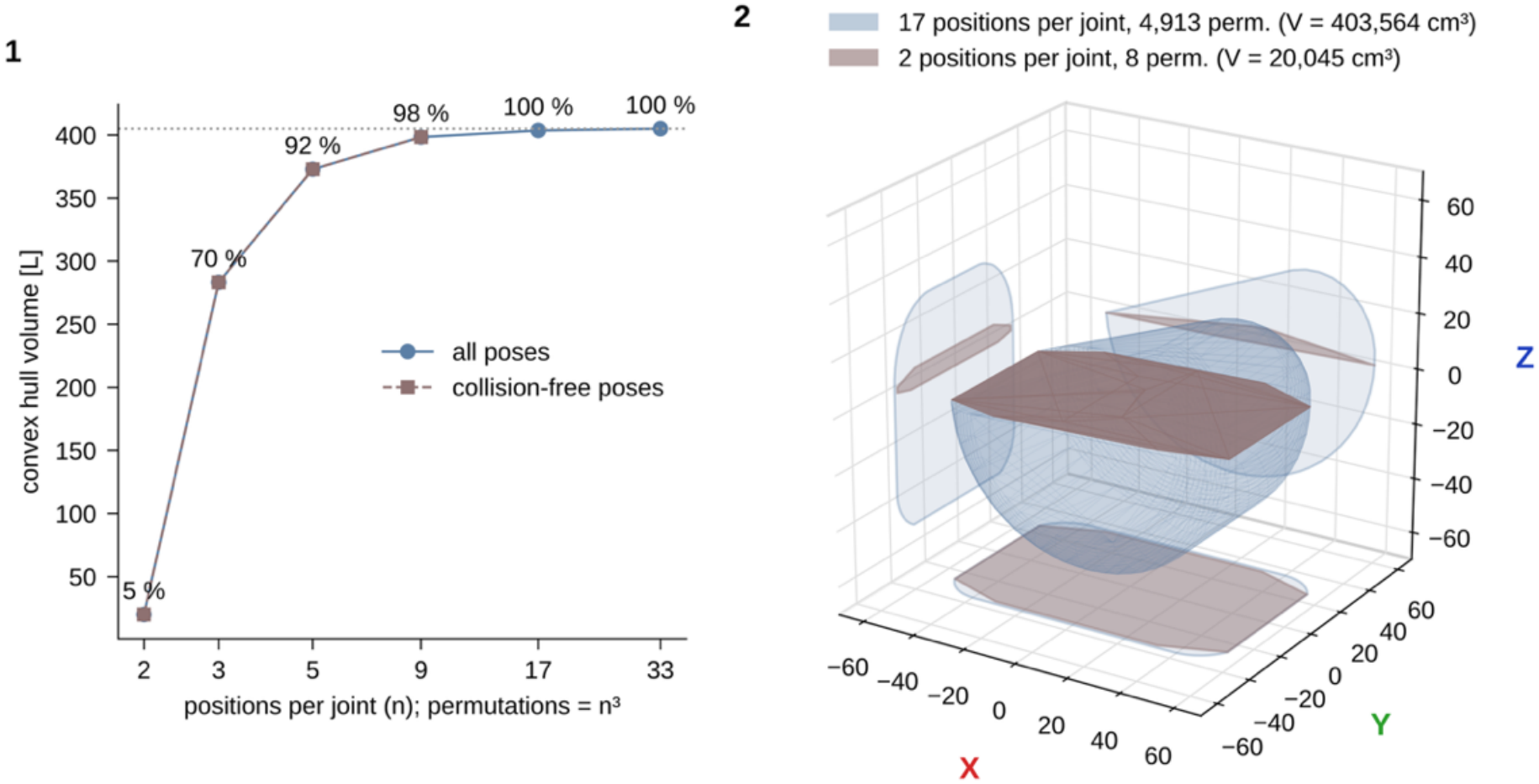
Dependence of the tROM volume on the number of positions per joint. **(1)** Volume of the 3D convex hull (both chelicerae) for n = 2, 3, 5, 9, 17 and 33 positions per joint (n^3^ permutations per chelicera), computed by forward kinematics in Python; percentages refer to the volume at n = 33; squares, volumes excluding poses with collisions of the fixed or free ramus with the body (checked up to n = 9); **(2)** converged tROM (17 positions per joint; blue; V = 403,564 cm^3^) compared with the tROM based on the eight classical permutations (brown; V = 20,045 cm^3^). Axes as in Fig. 2; units in cm.

### Metric implications

The chelicera measured 59.9 cm (trochanter, from the epistome to joint 2: 32.5 cm; chela, from joint 2 to the tip of the fixed ramus: 27.5 cm; free ramus: 16.7 cm; component values rounded), corresponding to ∼39% of the model’s total length (154.7 cm, excluding the chelicerae; Table 1). When the free ramus was opened to 89.5°, a maximum gape of 15.1 cm was achieved at its tip and 6.7 cm at half its length. In the transport position (permutation 7), the nearest point of the chela was 4.7 cm from the surface of the epistome/labrum complex, whereas the folded chela was only 1.4 cm below the ventral body surface. During the sweeping movement of joint 1, the extended chela tip traveled 163 cm and passed 53.7 cm below the epistome, i.e., ∼37 cm beyond the tips of the prosomal appendages (Fig. 1.1).

### Hydrodynamic estimates

The chelicerae increased the frontal area of the body (425 cm^2^) by 14% when directed forward, by 18 to 21% when folded beneath the body, and by 119% when hanging vertically (Fig. 5.1–5.5). During the sweeping movement of joint 1, the moment of inertia associated with the added mass was 3.5 times greater than the chelicera’s own moment of inertia (approximate mass: 0.32 kg), and the movement was dominated by hydrodynamic drag, which was concentrated in the distal half of the chelicera (Fig. 5.6; Table 2). Terminal velocity was reached within the first ∼25° of movement (Fig. 5.8). A strike lasting 0.5 to 1 s required a torque of ∼5 to 30 N m and produced tip velocities of 1.7 to 3.5 m/s, whereas a strike as rapid as that of a large mantis shrimp (∼25 ms; deVries et al., 2012) would have required a torque of ∼7,000 to 12,000 N m (Fig. 5.7). The return movement, performed with the chela folded, was subjected to approximately nine times less hydrodynamic drag and was ∼2.8 times faster at the same torque.

**Figure 5.**
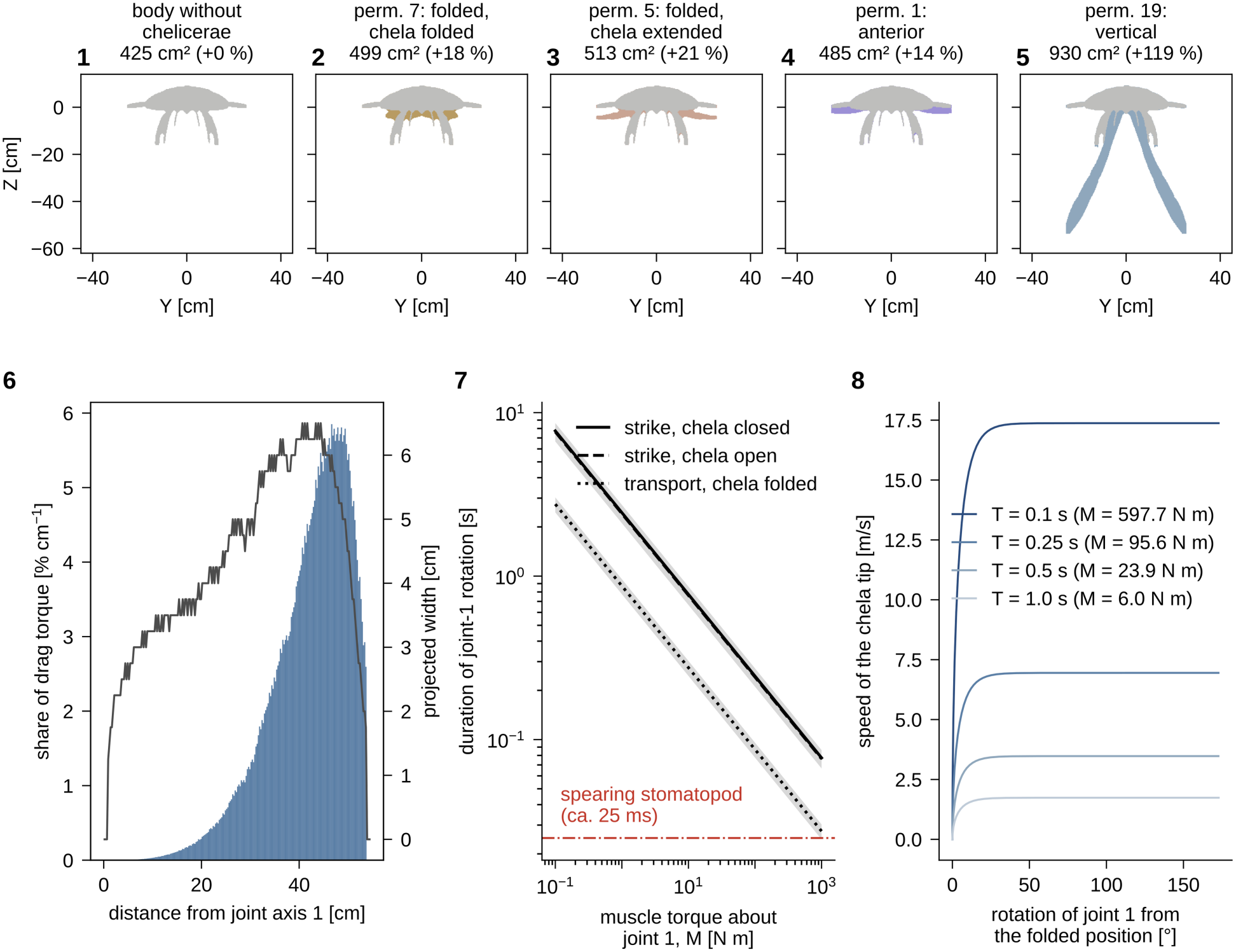
Quasi-steady hydrodynamic estimates. **(1–5)** Frontal area in anterior view (projection onto the YZ plane), as a proxy for pressure drag during forward swimming: **(1)** body without chelicerae; body (gray) with both chelicerae (colored): **(2)** folded beneath the body with the chela folded (permutation 7), **(3)** folded with the chela extended (permutation 5), **(4)** directed anteriorly (permutation 1), and **(5)** hanging vertically (permutation 19); values give the frontal area and its change relative to the body alone. **(6–8)** Strike, i.e., rotation of the chelicera about joint axis 1 from the folded to the anterior position (173.0°): **(6)** distribution of the drag torque along the chelicera (bars; chela closed) and projected width perpendicular to the direction of motion (line); **(7)** duration of the movement as a function of a constant muscle torque M for the strike with the chela closed (solid) and open (dashed) and for the return movement with the chela folded (dotted); gray bands, drag coefficient 0.8–1.4; red line, strike duration of the large spearing stomatopod *Lysiosquillina maculata* (Fabricius, 1793) (deVries et al., 2012); **(8)** speed of the tip of the chela for torques producing strike durations of 0.1, 0.25, 0.5, and 1 s.

## Discussion

*A solution to the “elongate chelicera problem.”* The analysis reveals that the chelicerae of pterygotids, articulated via a horizontal transverse joint axis allowing extensive motion at both proximal joints, could have conveyed captured prey directly to the oral region. With the trochanter positioned backward beneath the body and the chela folded forward toward the midline, the tips of both chelae converged less than 6 cm from the epistome, resembling the opposing jaws of forceps (Fig. 1.2, 1.3). Prey seized by one or both chelae would then have been transferred to appendage II and the gnathobases of appendages II–VI, structures better adapted for killing and dismembering than the chelicerae themselves (see below).

This makes the bottom-up mechanism, previously deemed unlikely (Schmidt and Melzer, 2024) based on motion ranges of 120° and 145°, a plausible solution to the “elongate chelicera problem” if ranges of ∼173–179° are considered. The advantage of this mode lies not in reach but in transport efficiency: the anterior reach of the chela tip (53.7 cm) differs little from that in our prior study (52.8 cm), while ventral reach increased only slightly (∼54 cm vs. 47.4 cm; Schmidt and Melzer, 2024), yet the tip now approaches the epistome to within 6 cm.

Such motion ranges are exceptional for bicondylar hinge joints and exceed those documented in extant *Ischyropsalis* species (up to 121.1° and 158.6°; Schmidt et al., 2024), though parallels exist. In *I. muellneri*, joint 2 approaches 160°, and specialized articulations like the body-coxa joint in copepods (∼110°; Manton, 1977) can substantially enhance individual joint mobility. As in any range of motion analysis, our values represent the theoretical upper limit imposed by cuticular constraints; muscles, tendons, and arthrodial membranes would have reduced the actual range (Schmidt et al., 2024). The same applies to the dorsal portion of the movement envelope (permutations 11–13), which occurs when the chela passes above a forward-directed trochanter during flexion; this position is kinematically feasible but not part of the proposed capture sequence.

With a maximum gape of ∼15 cm at the tip and ∼7 cm midway along the free ramus, *Acutiramus* could have captured prey up to ∼15 cm in diameter, though secure gripping would have required prey of ∼5–10 cm, the range in which the denticles of both rami interlock. This size range aligns with associated phyllocarids and lightly armored fishes such as pteraspids and acanthodians (Braddy, 2023). Since the folded chela lay just 1.4 cm below the ventral body surface, larger prey would have been held by the partially extended chela in front of the oral region rather than transported beneath the body.

*Resting posture, swimming, and life position.* Flume experiments and computer simulations suggest that large pterygotids were inefficient swimmers, as their swimming appendages likely generated insufficient thrust (Knight, 1997; cf. Plotnick, 1985), though the keeled telson may have served both as a rudder and a propulsive organ (Plotnick and Baumiller, 1988; Braddy and Gass, 2023; Braddy, 2023). Their hunting strategy did not require high-speed swimming, since their prey consisted of similarly slow-moving organisms. *Slimonia* Page, 1856 and *Acutiramus* are frequently linked to lightly armored prey (see above), *Erettopterus* Salter in Huxley and Salter, 1859 to thelodonts, and *Pterygotus* Agassiz, 1844 and *Jaekelopterus* Waterston, 1964 to osteostracans and heavily armored, slow-swimming placoderms (Morrissey et al., 2004, 2006; Braddy, 2023). A predator only needs to be marginally faster than its prey, and pterygotid chelicerae were specialized for rapid prey capture (Selden, 1984). Bicknell et al. (2023a) reconstructed the chelicerae of *Acutiramus* in a forward-directed attack posture, which they argued would have been energetically demanding to maintain. They proposed that the chelicerae may have been rotated ventrally during passive swimming, a hypothesis requiring further testing through range-of-motion and fluid-dynamic analyses. In their alternative model (Bicknell et al., 2023a, figs. 8B, 9B), the trochanter remains anteriorly oriented while only the chela rotates downward. However, as we previously noted (Schmidt and Melzer, 2024), prey could not have been transferred to the mouth from this configuration, so it cannot represent the posture used for prey transport. Knight (1997) quantified hydrodynamic drag across five cheliceral positions and found the lowest resistance when the chelicerae pointed forward along the midline, comparable to a swordfish’s rostrum (Aleyev, 1977). The next most efficient posture was with the chelicerae folded beneath the carapace, increasing drag by about 10%, followed by backward-directed and hanging positions. When extended laterally and forward, as often depicted in reconstructions, drag increased by 35% compared to a chelicerae-less model. Our frontal area calculations align with these findings, as hanging chelicerae more than doubled this area, while folded (18–21% increase) and forward-directed (∼14% increase) postures showed smaller differences (Fig. 5.1–5.5). Still, frontal area alone does not fully capture pressure drag. Extended chelicerae would have been unable to strike prey rapidly from an already extended position. We therefore argue that the chelicerae remained folded beneath the body both at rest and during swimming (permutations 5–8), a hydrodynamically advantageous posture that also served as the starting position for the strike.

Braddy (2023) largely interpreted pterygotids as nekto-benthic hunters that swam just above the seafloor and searched for prey with their appendages, a view supported by the palpiform nature of appendage II (Selden, 1986; Lamsdell, 2025). Our model refines this perspective. During the strike, the chela tip followed an arc that brought it to ∼54 cm below the epistome, ∼37 cm beyond the tips of the prosomal appendages (Fig. 1.1). Assuming a horizontal body posture, such a strike would have required *Acutiramus* to swim or hover at least ∼54 cm above the substrate, matching the chela’s reach below the epistome. Given the limited size of the swimming paddles (Knight, 1997), this likely involved slow swimming or stationary hovering rather than active pursuit. This ecological interpretation differs from that proposed for other large predatory eurypterids. *Megalograptus* Miller, 1874 and *Mixopterus* Ruedemann, 1920 possessed elongated, spined prosomal appendages that, when analyzed using the same kinematic marionette approach, functioned as capture baskets and impaling tools (Schmidt et al., 2022). Such appendages align with seizing prey on or near the seafloor, including benthic trilobites.

Pterygotids lacked comparable spinose prey-handling limbs and instead relied on elongate chelicerae capable of striking from below. Combined with evidence of relatively slow nektonic prey, this supports a hunting strategy well above the substrate rather than a mere limitation of their anatomy.

### The strike

We reconstruct the strike as a pendulum-like movement of the trochanter, beginning beneath the body, passing through the vertical position, and ending in a forward-directed position, in a manner comparable to the predatory strike of a mantis shrimp, but involving considerably fewer joints (Fig. 1.1). Given the anterior position of the lateral eyes and the palpiform nature of appendage II, appendages II–V were probably held extended horizontally to keep them outside the movement trajectory. The chela was straightened and the free ramus closed in a single continuous movement. The reverse movement, bringing the trochanter backward and folding the chela forward, would have brought the prey to the oral region. The chelicerae therefore did not thrust forward but were set in motion from below. This movement does not require the elbow joint whose absence led Laub et al. (2010) to reject a forward, C-spring-like thrust of the chela (Laub et al., 2010, p. 40), since the joint at the base of the chela effectively fulfilled this function. A comparable jack-knifing, stomatopod-like catching motion has been hypothesized for the much shorter great appendage of the Cambrian megacheiran *Yohoia tenuis*, whose elbow joint is interpreted as the precursor of the chelicerate elbow joint (Haug et al., 2012).

Stomatopods are known for their extremely rapid strikes, but strike velocity depends on the prey-capture mechanism and the size of the animal. Large mantis shrimps that impale their prey and capture them by ambush, even though the prey may evade the attack, achieve velocities of only ∼2.3 m/s, with strikes lasting ∼25 ms (deVries et al., 2012). In the case of *Acutiramus*, our quasi-steady estimates (Fig. 5.6–5.8) indicate that the chelicerae, which were ∼60 cm long, had to accelerate a substantial mass of water and were subjected primarily to hydrodynamic drag. A strike comparable to that of a stomatopod would therefore have required unrealistically high torques, exceeding 7,000 N m. Realistic strike durations were probably ∼0.5 to 1 s, with tip velocities of ∼1.7–3.5 m/s. These values are comparable to those of large mantis shrimps that impale their prey, but were achieved at the end of a considerably longer lever arm. The return movement with the chela folded was substantially less costly from a hydrodynamic perspective. Furthermore, since drag was concentrated in the distal half of the chelicera, the slender chela of *Acutiramus* can be interpreted as an adaptation for reducing drag during the strike.

A reach of ∼54 cm in front of or below the epistome favors an ambush-based strategy. This interpretation is consistent with the relatively low visual acuity of *Acutiramus* (interommatidial angle, IOA, of 2.01° in *A. cummingsi*; Anderson et al., 2014), which does not preclude a predatory lifestyle. The only modern aquatic arthropod predator used as a reference by Anderson et al. (2014) and McCoy et al. (2015) was the stomatopod *Squilla* Fabricius, 1787 (IOA of 0.2–1.5°; Wehner, 1981). Moreover, even non-predatory insects, such as bees and butterflies, exhibit values below the 0.9° threshold used to define a predator (Land, 1997). Prey may have been detected at close range through tactile or chemosensory signals, or through their movements, particularly under dark conditions. Capture would have occurred through a strike from an ambush position, with the chelicerae leaving their folded posture only when the prey entered their reach (cf. deVries et al., 2012).

Acutiramus *as an effective predator.* Laub et al. (2010) argued that the chelicerae of *Acutiramus cummingsi* were ill-suited for predation, modeling the free ramus as a hollow structure with an estimated cuticle thickness of only 0.2–1 mm (0.5 mm in their reference specimen BMS E836; Laub et al., 2010, table 1). However, the free ramus consisted of solid cuticle, while the muscle cavity was confined to the proximal portion of the fixed ramus, as in *Limulus* Müller, 1785 (Bicknell et al., 2018, fig. 2E, F). This indicates that pterygotid chelicerae were structurally far more robust than previously thought, which also explains their frequent preservation compared to other body parts. In our model, the chelicerae primarily functioned in prey capture and transport to the mouth, while the actual killing and dismemberment were performed by the gnathobases (significantly more robust and equipped with denticulate structures) as well as the metastoma (Lamsdell, 2025). These components had been overlooked in earlier studies that dismissed *Acutiramus* as an ineffective predator.

Fossil evidence further supports pterygotid predation. Examples include perforations in the cephalothoracic shields of the heterostracans *Larnovaspis kneri* (Lankester, 1864) (Emsian, Ukraine; Lebedev et al., 2009) and *Lechriaspis patula* Elliott and Petriello, 2011 (Emsian, Utah; Elliott and Petriello, 2011); injuries in *Eurypterus* DeKay, 1825 and *Acutiramus* specimens from the Silurian Bertie Waterlime deposits (McKenzie and Nypaver, 2016); deformities in the trilobite *Spiniscutellum umbelliferum* (Beyrich, 1845), likely resulting from failed predation attempts by *Acutiramus* during molting (Bicknell et al., 2021); and possible pterygotid coprolites containing fragments of the trilobite *Denckmannites rutherfordi* Sherwin, 1968 (Bicknell et al., 2023b). Combined with our kinematic findings, these records suggest that even the slender chelicerae of *Acutiramus*, despite its limited visual acuity, formed an effective system for capturing and transporting prey.

### Methodological implications

The classical tROM records only the final positions of each joint (Schmidt et al., 2024). At large ranges of motion, this results in a substantial underestimation of the movement space. In this study, the envelope defined by the final positions forms a flat layer of ∼20 liters, whereas the chela moved through a volume of ∼405 liters. As few as three positions per joint were already sufficient to cover 70% of this volume (Fig. 4). The volumes defined by the final positions therefore remain comparable between studies using the same method (Supplementary Data 3), but should not be interpreted as actual movement spaces. Intermediate positions calculated using forward kinematics provide an effective solution.

### Outlook

Nineteenth-century reconstructions of pterygotids often depicted four-jointed chelicerae (e.g., Huxley and Salter, 1859), whereas Clarke and Ruedemann (1912) proposed a three-segment model. Kjellesvig-Waering (1964, p. 334–337) revived the four-joint interpretation, contending that a single elongated basal podomere could not have conveyed food to the mouth. He illustrated hypothetical feeding postures in which a second basal joint allowed the chelicera to form a triangular configuration (Kjellesvig-Waering, 1964, text-figs. 1–10).

Laub et al. (2010) re-examined BMS E837, the specimen Kjellesvig-Waering used to support his model, and demonstrated that the supposed articulation was merely a topographic irregularity in the rock surface. Their examination of pterygotid material from four museum collections likewise failed to reveal a convincing fourth joint. Bicknell et al. (2023a) also reconstructed the chelicerae with three articles, as in our current model.

Our findings confirm that a three-element chelicera is kinematically adequate for transporting prey to the mouth; an additional joint is therefore unnecessary to resolve the “elongate chelicera problem.” Nevertheless, the alternative interpretation remains testable using the methods applied here. Since joint axes, the forward kinematic chain, and the calculation of sROM and tROM have now been established for *Acutiramus*, a hypothetical joint can be computationally inserted at various positions along the trochanter, with different axis orientations and motion ranges. The resulting reach, movement space, and postures can then be directly compared with those of the three-joint model. Such an analysis would not invalidate the three-joint reconstruction but would illustrate how strongly kinematic conclusions depend on the interpretation of a single fossil structure.

To constrain the hypothetical joint, it should be combined with a re-examination of the original specimens cited in earlier studies, using their illustrations and photographs to search for morphological correlates of an articulation (e.g., articular condyles, arthrodial membranes, or muscle attachment sites). We plan to pursue this in a separate investigation.

## Conclusions

A bottom-up, pendulum-like movement of the chelicerae, from a position beneath the body and around a horizontal, transverse joint axis, with ranges of motion of ∼173–179° at both proximal joints, allows the tips of the two chelae to meet less than 6 cm from the oral region, thereby resolving the “elongate chelicera problem.” *Acutiramus* could capture prey with a diameter of up to ∼15 cm and strike at distances of up to ∼54 cm in front of or below the epistome. Together with its robust chelicerae, gnathobases, and praedichnia (fossil traces of predation), these findings support the interpretation of the animal as an effective predator. It is likely that the chelicerae remained folded beneath the body both at rest and during swimming. This posture was hydrodynamically advantageous while also providing the starting position for the attack movement. The attack movement was dominated by hydrodynamic drag and added water mass. Durations of ∼0.5–1 s and tip velocities of 1.7–3.5 m/s are plausible.

Furthermore, the movement required the animal to be at least ∼54 cm above the substrate, corresponding to the reach of the chela below the epistome. Pterygotids should therefore be reconstructed as slow-swimming predators that hunted by ambush, swimming slowly or maintaining a suspended position in the water. A tROM based exclusively on final positions captured only ∼5% of the space traversed by the chela. For joints with large ranges of motion, the inclusion of intermediate positions is necessary.

## Acknowledgments

We thank G. J. Knight for discussion of pterygotid swimming. This research received no external funding.

## Author contributions

M. S. conceived and conceptualized the study, developed the methodology, built and revised the 3D model, performed the kinematic and hydrodynamic analyses, wrote the code, and wrote the manuscript together with S. J. B. R. R. M. gave helpful advice and reviewed and proofread the manuscript. All authors approved the final version.

## Data availability statement

The 3D model exports (Wavefront OBJ) and the derived data tables are deposited in the Dryad Digital Repository and will become publicly accessible upon publication of the peer-reviewed article: https://doi.org/10.5061/dryad.vdncjszcc.

Supplementary Data 1–3 are provided as supplementary material accompanying this article.

Overview of the supplementary material:

**Supplementary Data 1.** Total range of motion (tROM) coordinates of the reference ball of the right chelicera for the 27 permutations (three positions per joint).

**Supplementary Data 2.** tROM based on the eight classical permutations per chelicera (end positions only).

**Supplementary Data 3.** Size-normalized comparison of the end-position tROM of *Acutiramus* and *Ischyropsalis*.

