## Supplementary material for "Seize it from below: a new kinematic approach to the “elongate chelicera problem” in *Acutiramus* (Pterygotidae, Eurypterida)"


**Supplementary Data 1.** total range of motion (tROM) with three positions per joint: translational coordinates (cm) of the center of the reference ball of the right chelicera for the 27 permutations (forward kinematics, validated against the Maya measurements of permutations 1–8). Positions: 1 = trochanter directed anteriorly / chela extended / chela closed; 2 = trochanter folded ventrally beneath the body / chela flexed / chela opened; 3 = mid-position (50% of the joint angle). Data for the left chelicera were obtained by mirroring Y. Distance = distance from the center of the epistome.

| Perm. no. | el1-el2-el3 | X | Y | Z | Distance |
|---|---|---|---|---|---|
| 1 | 1-1-1 | 53.717 | -26.179 | -1.995 | 59.79 |
| 2 | 1-1-2 | 31.790 | -33.979 | -0.918 | 46.54 |
| 3 | 1-2-1 | 5.374 | -1.140 | 2.340 | 5.97 |
| 4 | 1-2-2 | 11.803 | -23.530 | 2.664 | 26.46 |
| 5 | 2-1-1 | -53.559 | -26.179 | -4.566 | 59.79 |
| 6 | 2-1-2 | -31.665 | -33.979 | -2.963 | 46.54 |
| 7 | 2-2-1 | -5.049 | -1.140 | -2.977 | 5.97 |
| 8 | 2-2-2 | -11.391 | -23.530 | -4.082 | 26.46 |
| 9 | 1-1-3 | 44.353 | -34.594 | -1.598 | 56.27 |
| 10 | 1-2-3 | 4.006 | -13.644 | 3.006 | 14.53 |
| 11 | 1-3-1 | 32.053 | -13.492 | 27.172 | 44.13 |
| 12 | 1-3-2 | 23.625 | -29.090 | 12.057 | 39.37 |
| 13 | 1-3-3 | 26.708 | -24.203 | 23.250 | 42.89 |
| 14 | 2-1-3 | -44.217 | -34.594 | -3.819 | 56.27 |
| 15 | 2-2-3 | -3.609 | -13.644 | -3.472 | 14.53 |
| 16 | 2-3-1 | -28.503 | -13.492 | -30.875 | 44.13 |
| 17 | 2-3-2 | -21.980 | -29.090 | -14.847 | 39.37 |
| 18 | 2-3-3 | -23.676 | -24.203 | -26.331 | 42.89 |
| 19 | 3-1-1 | 1.288 | -26.179 | -53.738 | 59.79 |
| 20 | 3-1-2 | 1.025 | -33.979 | -31.787 | 46.54 |
| 21 | 3-1-3 | 1.113 | -34.594 | -44.367 | 56.27 |
| 22 | 3-2-1 | 2.663 | -1.140 | -5.221 | 5.97 |
| 23 | 3-2-2 | 3.379 | -23.530 | -11.619 | 26.46 |
| 24 | 3-2-3 | 3.245 | -13.644 | -3.815 | 14.53 |
| 25 | 3-3-1 | 29.078 | -13.492 | -30.334 | 44.13 |
| 26 | 3-3-2 | 13.477 | -29.090 | -22.845 | 39.37 |
| 27 | 3-3-3 | 24.837 | -24.203 | -25.239 | 42.89 |

### Supplementary Data 2 and 3

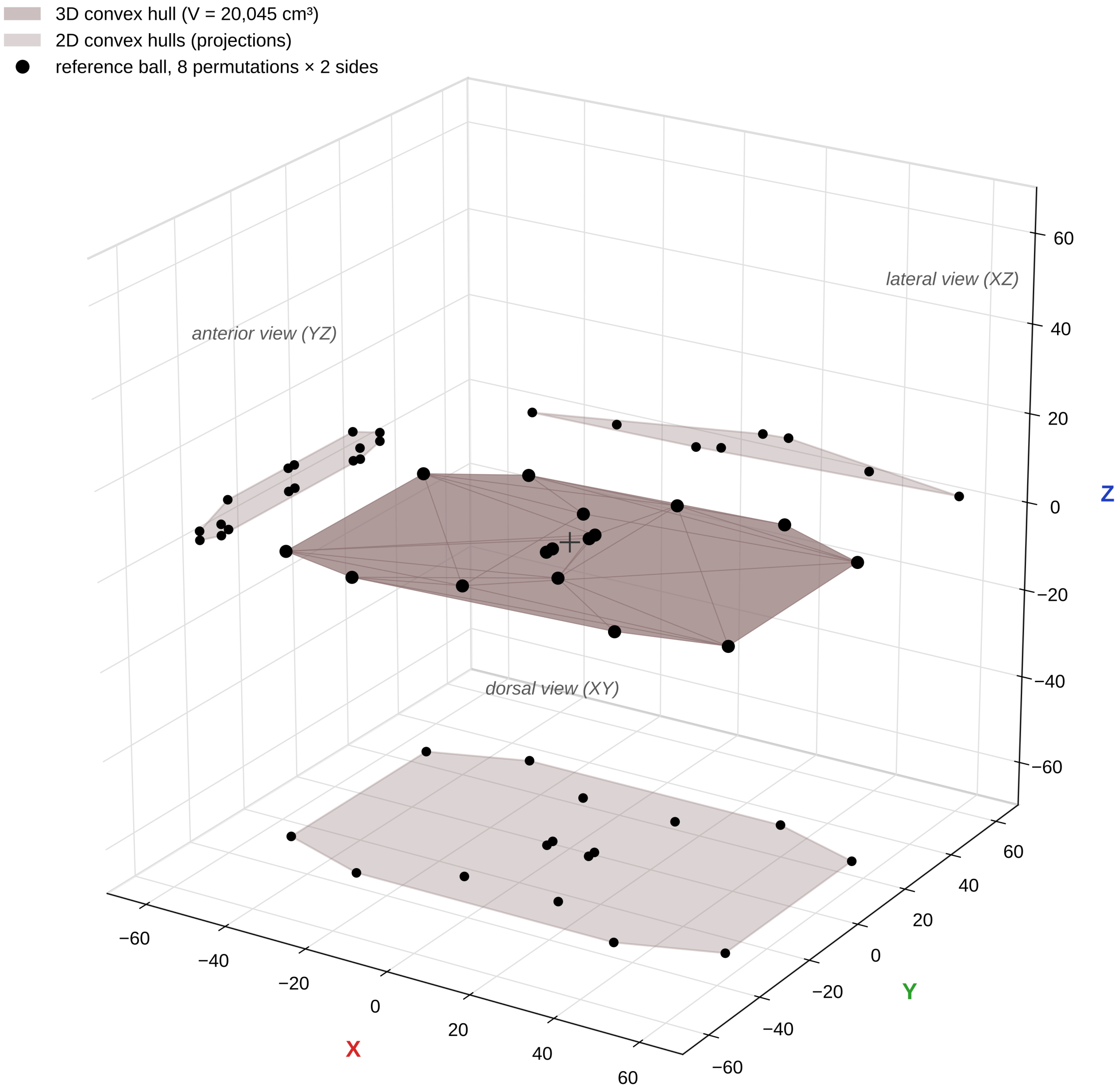



**Supplementary Data 2.** tROM of *Acutiramus* based on the eight classical permutations per chelicera (end positions only) measured in Autodesk Maya. 3D convex hull (center; V = 20,045 $cm^3$) and 2D convex hulls projected onto the XY, XZ and YZ planes. Axes as in Fig. 2; units in cm.

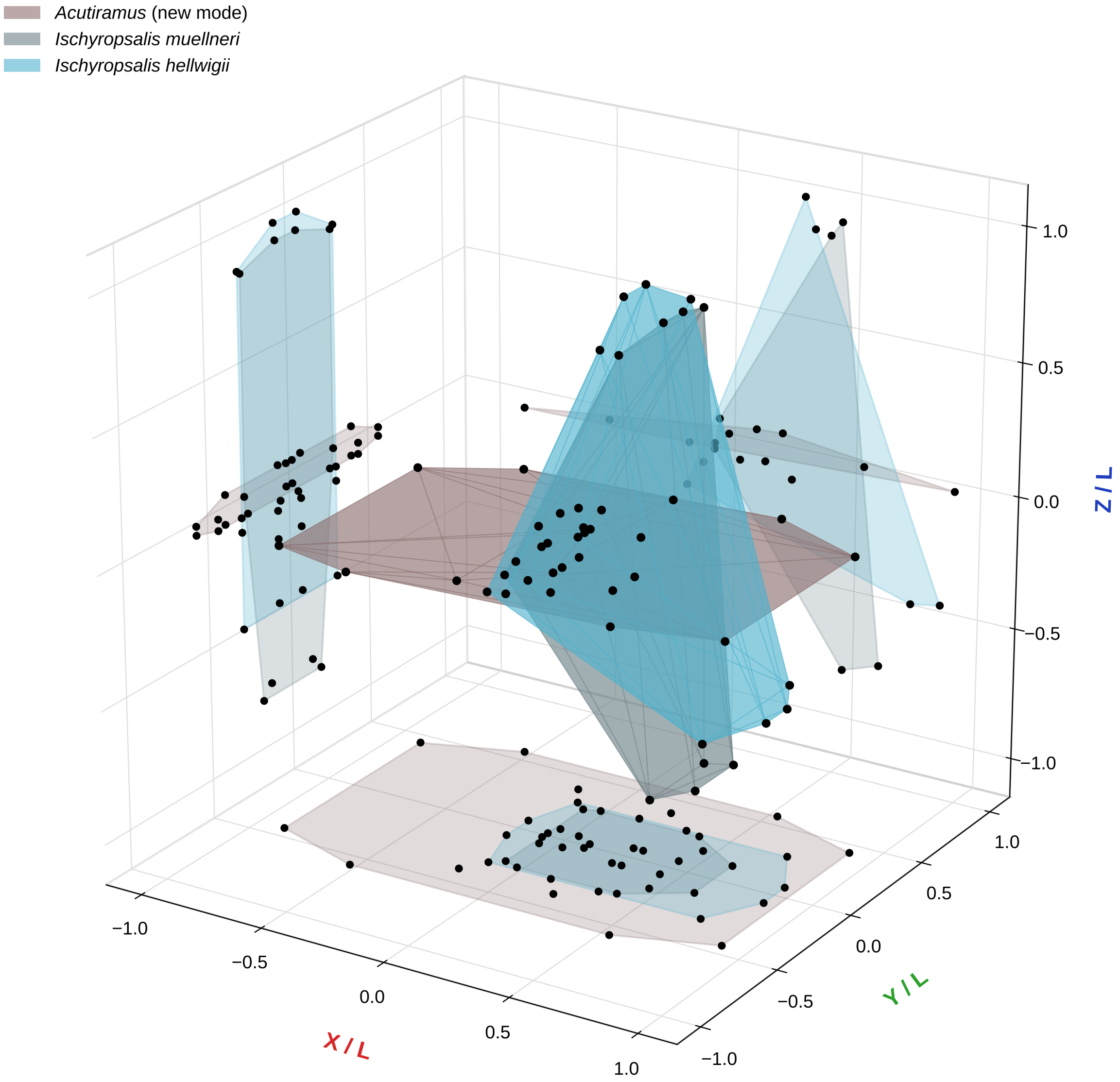


**Supplementary Data 3.** Size-normalized comparison of the classical end-position tROM (eight permutations per chelicera) of *Acutiramus* (new kinematic mode) with *Ischyropsalis muellneri* and *I. hellwigii* (SCL setting; data from Schmidt et al. 2024). Coordinates are divided by the respective chelicera length L (*Acutiramus* 59.9 cm, *Ischyropsalis* 0.5 cm; in both measured from the origin to the tip of the fixed ramus).
